# Chemical holdouts reveal limited generalization in AI-guided LNP discovery

**DOI:** 10.64898/2026.12.02.770558

**Authors:** Dimitar Georgiev, Lorenzo G. Stigliano, Fergus Imrie, Molly M. Stevens

## Abstract

Machine learning (ML) methods are increasingly used to guide lipid nanoparticle (LNP) discovery, yet their ability to generalize across lipid chemistries remains largely unexplored. Here, we show that conventional evaluation protocols based on random and scaffold splits can substantially overestimate predictive performance and generalization to previously unseen chemistries. Across three experimental datasets, we find that established ML methods for LNP transfection prediction and virtual screening often approach or fall below simple mean-prediction and random-selection baselines, respectively, when evaluated on unseen lipid components and libraries. These findings highlight the need for evaluation protocols that reflect the chemical novelty of prospective screening to establish when ML models can reliably guide LNP discovery.

---

Machine learning (ML) methods are emerging as increasingly important tools for lipid nanoparticle (LNP) discovery, promising to reduce the experimental search required to identify effective delivery systems (1, 2). A prominent application in this context is virtual LNP screening, where ML models are used to predict the delivery performance of candidate lipids and LNP formulations *in silico*, and prioritize candidates for synthesis and experimental testing (3–8). These approaches have helped identify ionizable lipids with improved mRNA delivery to muscle and immune cells (3, 4), optimize multicomponent LNP formulations (7), and identify lipids for pulmonary mRNA delivery in mice and ferrets (5). More recently, LUMI-lab combined a molecular foundation model with active learning and automated experimentation to identify brominated-tail ionizable lipids that improved mRNA delivery in human bronchial cells and enabled gene editing in mouse lung epithelial cells (8).

These virtual screening systems rely on supervised ML models that are first trained on a set of experimental measurements, most commonly transfection efficiency, and then used to evaluate and rank much larger virtual candidate libraries (Figure 1A). Effective virtual LNP screening thus relies on the ability of these models to generalize across chemical spaces and learn meaningful structure–function relationships that enable accurate prediction for lipids and formulations beyond those encountered during training. Achieving this requires both effective modeling strategies and sufficiently diverse training data. Despite recent advances in robotic synthesis and automated experimentation, however, the experimental datasets that underpin prominent ML models for virtual LNP screening remain limited in size and chemical coverage, comprising hundreds to a few thousand experimental measurements across one or two cell lines (3, 4, 6– 8). Furthermore, given the combinatorial complexity of the LNP design space, these datasets are typically constrained to variations of the ionizable lipid alone, generated using three- or four-component reaction (3-CR or 4-CR) chemistries across a limited set of headgroup, tail and linker components (3–5, 8). As such, experimental LNP datasets used for model training and evaluation remain relatively small and clustered, covering only a small fraction of the chemical space explored during virtual screening. These limitations raise important questions about whether current evaluation and benchmarking protocols adequately assess the generalization required for virtual LNP screening. Such evaluations typically involve splitting the available experimental data into training and test sets, which are used to assess model performance on unseen samples. The choice of splitting strategy determines the type of generalization being evaluated and can substantially affect reported performance, particularly when samples are chemically related. In these settings, common approaches based on random splitting can place structurally related lipids or formulations in both training and test sets and introduce substantial chemical overlap. This is particularly problematic for LNP datasets generated using combinatorial 3-CR or 4-CR synthesis, where many ionizable lipid candidates share the same headgroup, tail or linker components. As a result, reported performance may reflect interpolation among familiar chemical components rather than generalization to chemically novel candidates, and lead to overly optimistic estimates of virtual screening performance. Beyond random splitting, Bemis–Murcko scaffold splits (9) have also been explored in ML-guided LNP discovery (4, 10). However, as shown in small-molecule drug discovery (11), scaffold separation may not appropriately capture chemical diversity and can similarly result in overestimating virtual screening performance. Furthermore, whether Murcko scaffold splits adequately capture the types of chemical novelty relevant to LNP discovery and virtual screening remains unclear.

**Figure 1:**
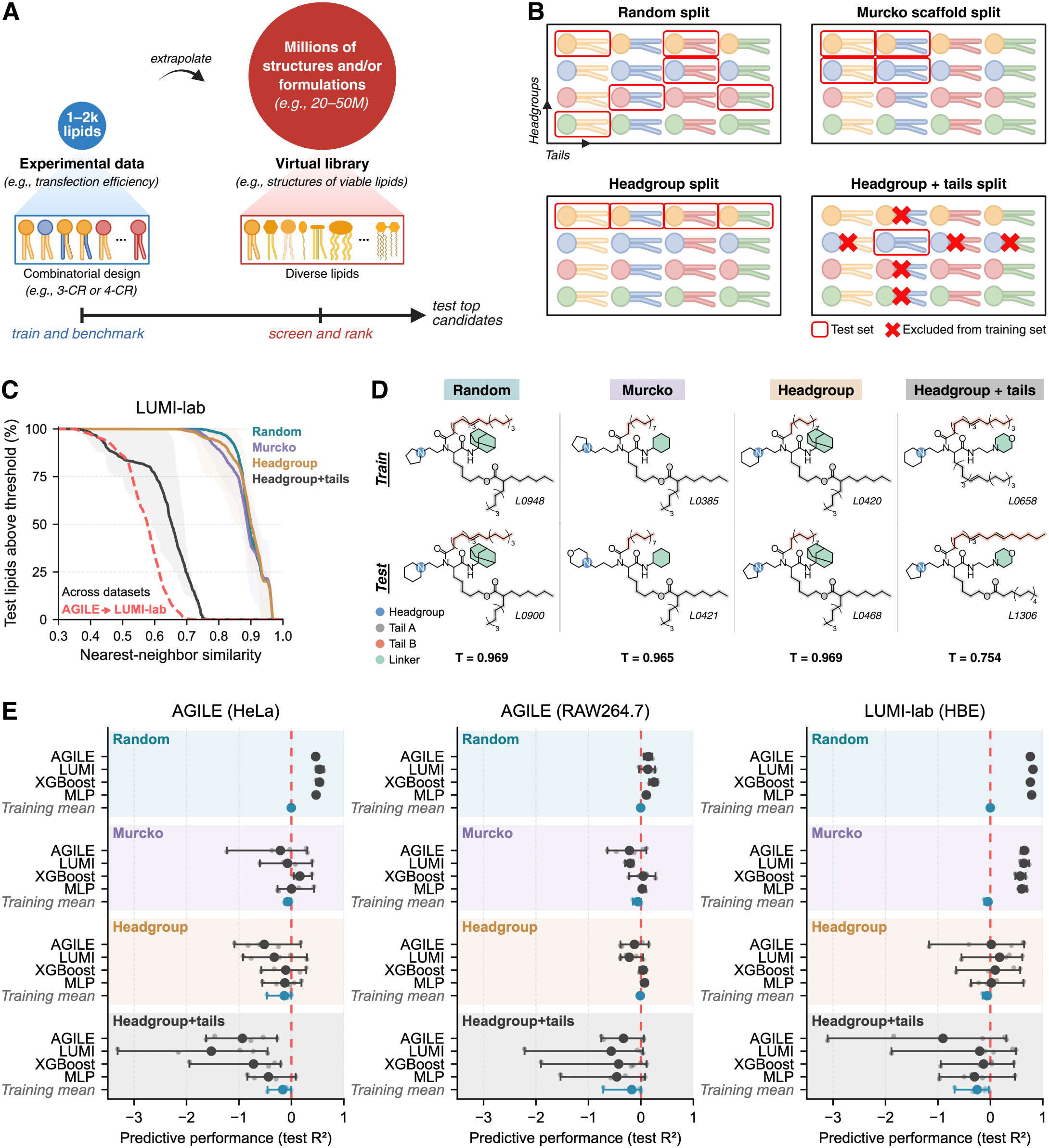
Chemical component holdouts reveal limited generalization in LNP transfection prediction. **A**, Schematic of virtual LNP screening. **B**, Schematic of the four train–test splitting strategies evaluated in this study. Scaffold grouping is illustrative. **C**, Nearest-training-neighbor atom-pair count Tanimoto similarity across the four splitting strategies. Curves and shading show the mean and minimum–maximum range across *n* = 5 repeats. The red dashed curve compares each LUMI-lab lipid with its nearest AGILE neighbor. **D**, Closest training–test lipid pairs from a selected holdout for each splitting strategy. T denotes atom-pair count Tanimoto similarity. **E**, Test-set performance of established ML models on three transfection prediction datasets under each of the four splitting strategies, compared with a simple predictor returning the training-set mean. Plots show mean *R*^2^ (large points), minimum–maximum ranges (whiskers), and individual results (small points) across *n* = 5 repeats.

Here, we systematically evaluate the ability of recent deep learning models and standard ML methods for LNP discovery to generalize across lipid components and chemistries, revealing a substantial gap between performance on conventional benchmarks and practical virtual LNP screening.

We investigate two prominent previously published deep learning models for LNP transfection prediction and ionizable lipid discovery, namely AGILE (4) and LUMI (8), alongside two simpler ML approaches based on extreme gradient boosting (XGBoost) (12) and a multilayer perceptron (MLP) (13). We evaluate these models using the experimental datasets from the AGILE (4) and LUMI-lab (8) studies. The AGILE dataset comprises LNP transfection measurements for 1,200 ionizable lipids generated through 3-CR chemistry (one headgroup and two tails), evaluated in HeLa and RAW264.7 cells (4, 14). Similarly, the LUMI-lab dataset comprises LNP transfection measurements for 1,920 ionizable lipids based on 4-CR chemistry (one headgroup, two tails, and one linker), evaluated in human bronchial epithelial (HBE) cells (8, 15). Within each library, formulations varied only in the ionizable lipid and were evaluated using a standardized automated protocol, with all other lipid components and molar ratios held constant. We fine-tuned the released pretrained models separately for each of the three transfection endpoints and evaluated their predictive performance under four train–test splitting strategies (see Methods): random splits, whole-lipid Murcko scaffold splits, headgroup holdouts, and joint headgroup+tails holdouts (Figure 1B). In the combined headgroup+tails holdout setting, models were tested on lipids with unseen headgroups and tails that were absent from the training data, aiming to probe the type of generalization required during common large-scale virtual screening campaigns.

To quantify the chemical overlap between training and test sets imposed by each splitting strategy, we measured the atom-pair count Tanimoto similarity (16) between test and training lipids within the AGILE and LUMI-lab libraries (Figures 1C and S1). Under random splitting, test lipids remained highly similar to lipids in the training set, with mean nearest-training-lipid similarities of 0.900 for LUMI-lab and 0.919 for AGILE. These values remained high under Murcko scaffold splitting (0.886 and 0.881, respectively) and headgroup splitting (0.895 and 0.879, respectively). Further analysis revealed that Murcko scaffold splitting does not reliably ensure novelty in lipid components between training and test sets: in the LUMI-lab library, every test lipid contained a headgroup and tails that were also present in the training set (Figure S2). In contrast, withholding headgroups and both tails reduced similarity to 0.631 in LUMI-lab and 0.736 in AGILE, approaching the cross-library similarity of 0.567 between LUMI-lab and AGILE (0.629 for the reverse comparison). Examining the closest training–test pairs from the LUMI-lab library, we observed that random, Murcko and headgroup splits placed almost identical lipids across the training and test sets, whereas the joint headgroup+tails holdout produced greater structural separation (Figure 1D).

Following this, we investigated the impact of structural overlap between the training and test datasets on measured model performance. To this end, we benchmarked predictive performance across the four splitting strategies and four models: AGILE, LUMI, XGBoost with 2D physicochemical and topological RDKit descriptors (17), and an MLP with Morgan fingerprints (18). We compared their performance with a simple baseline predictor returning the training-set mean. We performed five evaluations per model, dataset and splitting strategy, using a common regression protocol (see Methods). The results of our experiments are summarized in Figure 1E (see Table S1 for full results). Under random splitting, all four learned models achieved positive mean test *R*^2^, ranging from 0.46 to 0.54 on AGILE-HeLa, 0.10 to 0.25 on AGILE-RAW264.7, and 0.76 to 0.81 on LUMI-lab. Performance declined under Murcko scaffold splitting for all three datasets, but remained relatively high on LUMI-lab (*R*^2^ = 0.57–0.65). Headgroup holdouts further reduced performance, with the mean *R*^2^ of AGILE on the AGILE-HeLa dataset falling from 0.46 under random splitting to *−* 0.52 under headgroup splits. Similarly, LUMI’s score on its own library fell from 0.81 to 0.18. The most pronounced degradation occurred when both headgroups and tails were withheld. All 12 model–dataset combinations had negative mean *R*^2^, with 10 of 12 performing worse than the constant baseline predictor returning the training-set mean. AGILE achieved mean *R*^2^ =*−* 0.93 on AGILE-HeLa and *−* 0.33 on AGILE-RAW264.7, while LUMI reached *−* 0.20 on LUMI-lab. Likewise, Pearson correlations declined from 0.685 under random splitting to *−*0.060 under headgroup+tails holdout for AGILE on AGILE-HeLa, and from 0.905 to 0.527 for LUMI on LUMI-lab (Figures S3 and S4). For context, the original studies reported correlations of 0.573 for AGILE under scaffold-based splitting (4) and 0.832 for LUMI under fivefold cross-validation (8). Although LUMI retained a moderate overall correlation, its correlation among the experimentally best 25% of test lipids declined from 0.709 to 0.112 across these splits, compared with the published value of 0.63 (8). Furthermore, across all datasets and splitting strategies considered, AGILE and LUMI showed no consistent advantage over the simpler descriptor-based XGBoost and fingerprint-based MLP baselines, further highlighting the challenge of generalization to novel chemistry.

To test whether the decline in predictive performance could be attributed to reduced training-set size under headgroup+tails holdouts (Table S2), we conducted control experiments using identical test lipids and matched numbers of training records and unique structures. In the controls, we allowed the test headgroups and tails to appear in training through other lipids, while keeping the test molecules themselves held out (see Methods). We also evaluated larger component-exposed training sets containing approximately 80% of each library to assess the contribution of training-set size. At matched training-set sizes, component exposure increased mean test *R*^2^ from *−* 0.93 to 0.31 for AGILE on AGILE-HeLa, from *−* 0.33 to *−* 0.04 for AGILE on AGILE-RAW264.7, and from *−* 0.20 to 0.42 for LUMI on LUMI-lab (Figure S5). For comparison, reducing the component-exposed training sets from approximately 80% of each library to the matched sizes decreased mean test *R*^2^ by 0.14 on AGILE-HeLa, 0.13 on AGILE-RAW264.7, and by 0.25 on LUMI-lab. Therefore, smaller training sets alone did not explain the performance losses. These results highlight the importance of chemical coverage over dataset size for achieving generalization to new lipid components.

Next, we examined the implications of the decline in predictive accuracy under chemical holdouts for virtual screening. Using held-out predictions, we ranked unique lipid structures and simulated candidate selection at varying screening budgets on the AGILE and LUMI-lab datasets, counting the number of hits (i.e., top 20% of lipids) under different training and testing regimes (see Methods). Hit recovery curves showed substantial losses under joint headgroup+tails holdouts compared with random-split references (Figure 2A). At a 20% budget, mean hit recovery decreased by 73% for AGILE on AGILE-HeLa, 38% for AGILE on AGILE-RAW264.7, and 47% for LUMI on LUMI-lab.

**Figure 2:**
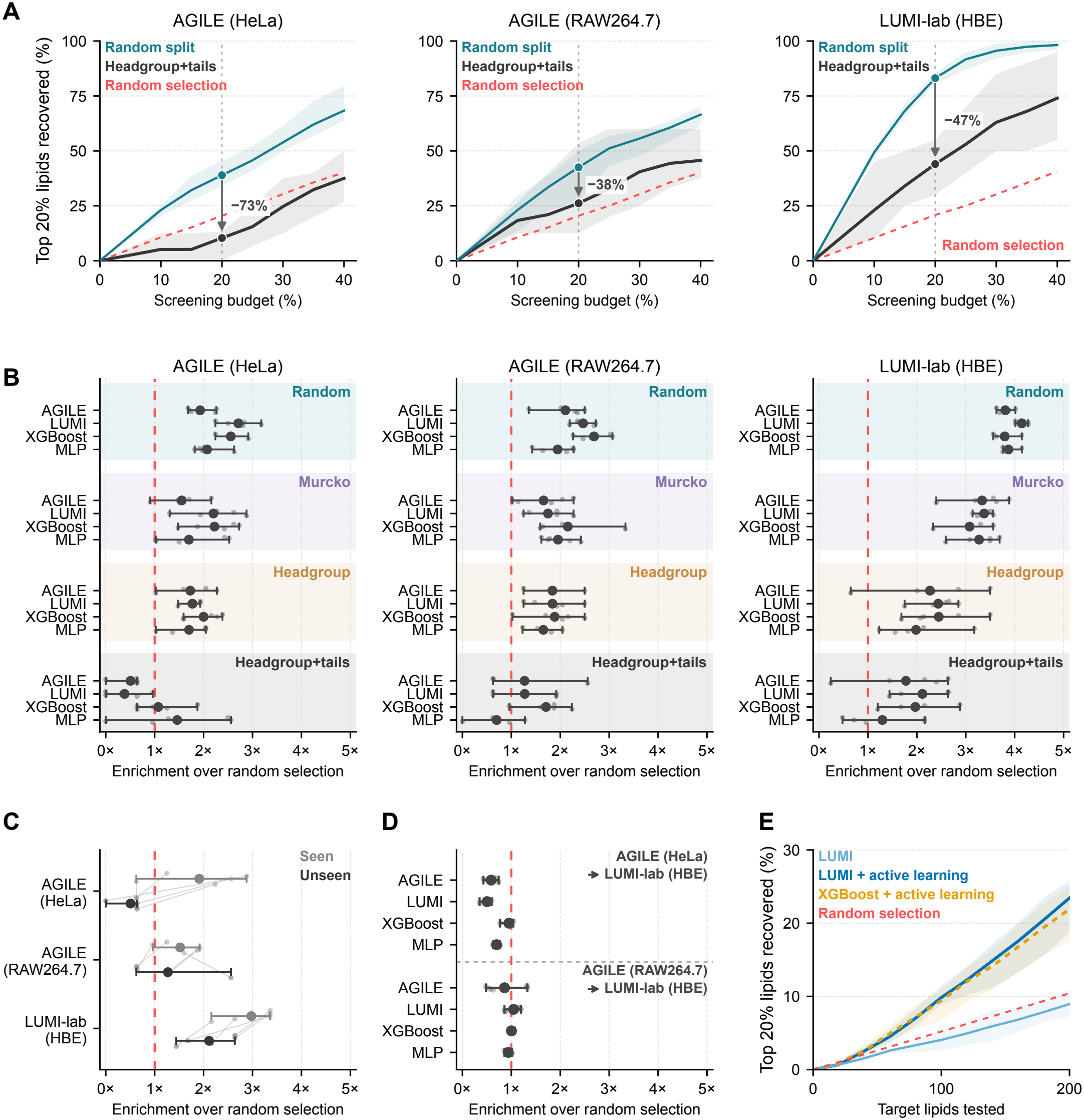
Virtual screening performance deteriorates markedly on unseen lipid components and across experimental libraries. **A**, Recovery of top-performing lipids under random and headgroup+tails splits. Arrows indicate relative recovery losses at a 20% screening budget. **B**, Screening enrichment of established ML models versus random selection across splitting strategies at a 20% budget. **C**, Matched component-exposure controls using identical candidate pools and training-set sizes. Lines connect matched comparisons. **D**, Cross-library screening of LUMI-lab using models trained on AGILE-HeLa or AGILE-RAW264.7. **E**, Sequential screening of LUMI-lab with frozen or actively updated models trained initially on AGILE-HeLa, over ten rounds of 20 candidates each. Hits were defined as the experimentally highest-performing 20% of each candidate pool. Red dashed lines indicate expected random-selection performance. Curves and large points show means across *n* = 5 evaluations, with shading and whiskers showing minimum–maximum ranges. Small points show individual results.

Building on these findings, we further evaluated the screening utility of AGILE and LUMI and systematically compared their performance with that of simple ML baselines across different data-splitting strategies. For each experiment, we measured screening enrichment relative to random selection at a fixed 20% screening budget, with an enrichment of one representing hit recovery equivalent to that expected from random selection. Figure 2B summarizes the results of these comparisons. As observed for transfection prediction, model performance declined markedly under more challenging splitting strategies. For AGILE on AGILE-HeLa, mean enrichment decreased from 1.93 under random splitting to 0.51 when the headgroup and both tails were withheld from training, with all five headgroup+tails holdouts yielding lower hit recovery than random selection. Performance also declined on the other two datasets: mean enrichment for AGILE on AGILE-RAW264.7 decreased from 2.11 under random splitting to 1.27 under headgroup+tails splits, while that for LUMI on LUMI-lab decreased from 4.15 to 2.11. Despite the decline, mean enrichment remained above the random-selection expectation for AGILE-RAW264.7 and LUMI-lab, although performance varied substantially across individual holdouts. Furthermore, across all three datasets, neither deep learning model consistently outperformed the two simpler baseline models for any of the four splitting strategies.

As for transfection prediction, we conducted control experiments using identical candidate pools and matched numbers of training records and unique molecular structures (Figure 2C). In the controls, we allowed the candidate headgroups and tails to appear in training through other lipids, while keeping the candidate molecules themselves held out (see Methods). This component exposure increased mean screening enrichment from 0.51 to 1.91 for AGILE on AGILE-HeLa, from 1.27 to 1.52 for AGILE on AGILE-RAW264.7, and from 2.11 to 2.98 for LUMI on LUMI-lab. Hence, screening performance remained substantially lower on unseen components even when training-set size and candidate pools were held constant.

We next tested screening across experimental libraries. To this end, we fine-tuned AGILE and LUMI models on the complete AGILE library using either HeLa or RAW264.7 measurements, and used the two models to rank all 1,920 LUMI-lab candidates at a 20% screening budget (see Methods). Across five training seeds, mean enrichment after training on AGILE-HeLa was 0.59 for AGILE and 0.50 for LUMI, with both models below random-selection expectation in every seed (Figure 2D). Similar results were observed after training on the AGILE-RAW264.7 dataset, with mean enrichment of 0.86 and 1.05, respectively. Overall, neither model provided a consistent screening advantage over random selection in these cross-library transfers, which combined changes in lipid chemistry, cell type and assay conditions.

To test whether experimental feedback could improve screening after cross-library transfer, we simulated sequential screening of the LUMI-lab library with active learning. Under this setup, the model was iteratively updated using transfection measurements from the top-ranked candidates predicted at each round, alongside a set of randomly selected candidates (see Methods). Starting from LUMI fine-tuned on AGILE-HeLa, we compared screening with and without active learning updates, using the same candidate-selection rule in both cases. After 200 lipids tested over 10 rounds, adaptive screening recovered a mean of 90 top-performing LUMI-lab lipids, compared with 34.4 for the frozen model and 40 expected from random selection (Figure 2E). These values corresponded to 23.4%, 9.0% and 10.4% recovery, respectively, yielding 2.25-fold enrichment relative to random selection for adaptive screening, compared with 0.86-fold for the frozen model. These experiments highlight the value of experimental feedback in adapting models to the target library, supporting the findings of platforms such as LUMI-lab. The benefits of iterative model updates apply beyond deep learning models, with a descriptor-based XGBoost model combined with active learning achieving comparable screening performance and recovering a mean of 84.2 hits (21.9%).

In this study, we systematically evaluated chemical generalization in AI-guided LNP discovery, building on recent work demonstrating the potential of combining predictive models with high-throughput experimentation. Our results demonstrate that strong performance on conventional benchmarks does not necessarily translate into reliable virtual screening across unfamiliar lipid chemistries. In particular, we showed that common evaluation strategies based on random and Murcko scaffold splits result in substantial chemical overlap between training and test sets, and can provide overly optimistic estimates of model performance on chemically unfamiliar lipids. Across three datasets and a range of standard ML and recent deep learning approaches, transfection prediction and virtual screening performance declined markedly under chemical holdouts, approaching or falling below simple training-set mean and random selection baselines, respectively.

Our findings highlight the need for more rigorous evaluation strategies in ML-guided LNP discovery that reflect intended model use. In particular, virtual screening benchmarks should account for chemical novelty and relevant experimental conditions, and report performance against appropriate baselines. Such evaluations will be essential for demonstrating effective screening and candidate selection. Model development should also be accompanied by investments in informative experimental datasets that adequately capture the chemical diversity required for robust training and evaluation. Indeed, our experiments demonstrated that chemical coverage can matter more for generalization than dataset size alone. Further advances in autonomous experimentation and characterization, as well as their integration with active learning, will be key to addressing this challenge and enabling the generation of diverse, high-quality experimental datasets at scale.

## Methods

### Data preparation

Each dataset contained ionizable lipid structures, which we used as inputs, and experimental transfection measurements from the corresponding LNP formulations, which we used as prediction targets. The AGILE library contained 1,200 lipid records generated through 3-CR chemistry using 20 headgroups, 12 aldehyde tails and five isocyanide tails, with separate measurements in HeLa and RAW264.7 cells (4). The LUMI-lab library contained 1,920 lipids generated through 4-CR Ugi chemistry using 20 amine headgroups, four aldehyde tails, four carboxylic acid tails and six isocyanide linkers, evaluated in HBE cells (8). During our analysis, we identified a connectivity error affecting all 1,920 deposited LUMI-lab structures, in which the attachment positions of the amine-derived headgroup and aldehyde-derived tail were interchanged relative to the reported Ugi products (8). We contacted the authors of the original paper, who confirmed our corrections and updated their dataset on Zenodo. All analyses use the corrected structures, whose connectivity matches the updated release.

Within each LNP library, only the ionizable lipid varied while the other lipid components and their molar ratios were held constant. Lipid synthesis and LNP formulation used automated liquid handling, and transfection was quantified using standardized cell-based luciferase assays within each study (4, 8). We used a common connectivity-based molecular representation across models, removing stereochemical annotations before generating molecular graphs, fingerprints and conformers. Records were grouped using canonical SMILES without stereochemistry. Records sharing connectivity were retained as separate observations for regression but assigned together in all train–test splits. Headgroups and tails were identified from the AGILE building-block annotations and by fragmenting the LUMI-lab structures and checking their building-block codes. We analyzed the published transfection measurements on their original log_2_ scales.

### Train–test splitting

All models used the same five train–test partitions within each splitting strategy. For random splits, we randomly divided the data into approximately 80% training and 20% test sets, keeping all records of the same molecular structure together. For Murcko splits, we grouped whole lipids by Bemis–Murcko scaffold (9), including a single empty-scaffold group for acyclic molecules. We distributed scaffold groups across five folds, balancing record counts. For folds containing less than 20% of the data, we added whole scaffold groups when this brought the test-set size closer to 20%. Test sets could therefore overlap across evaluations, but training and test scaffolds remained separate within each evaluation. Headgroup splits divided each library’s 20 headgroups into five groups, withholding one group per evaluation. Headgroup+tails splits used the same held-out headgroups together with subsets of tail identities covering approximately half the options at each tail position. We chose the held-out tails so that each tail identity was tested a similar number of times across evaluations. Identical tail fragments occurring at both positions were assigned together. Test lipids combined a held-out headgroup with two held-out tails, and no training lipid contained any of these held-out components. Mixed combinations were excluded from both sets for all headgroup+tails splits.

We targeted 80% training and 20% test data for random, Murcko and headgroup splits, although unequal scaffold group sizes led to some variation in Murcko splits (Table S2). For headgroup+tails holdouts, the exclusion of mixed combinations resulted in smaller training and test-set sizes: 192–288 training and 48–72 test records in AGILE, and 384 training and 96 test records in LUMI-lab. We left the fourth component in LUMI-lab (i.e., the isocyanide linker) unrestricted to maintain comparable headgroup-and-tail holdouts across the two libraries and avoid further reducing training and test-set sizes. In component-exposed controls, we used the same test lipids and matched the training-set sizes of the headgroup+tails holdouts. All partitions were constructed based on molecular structure, irrespective of transfection response values.

### Prediction models

AGILE (4) uses a graph neural network to encode molecular atoms and bonds, combining the learned representation with Mordred descriptors (19). Its graph encoder builds on MolCLR (20), with contrastive pretraining on general small molecules followed by further pretraining on virtual lipids. LUMI (8) uses a three-dimensional molecular transformer based on Uni-Mol (21) to encode atom types and interatomic distances. Its encoder was pretrained on general molecular conformations and subsequently on lipid-like structures. Both models use a regression head to predict transfection from the molecular representations. For the baselines, XGBoost (12) used RDKit (17) two-dimensional physicochemical and topological descriptors, and the MLP used Morgan fingerprints (18) with radius two and 2,048 bits, following the benchmark analysis by Xu *et al*. (2026) (8). The third baseline was a constant predictor returning the training-set mean.

### Model training and evaluation

We trained each model separately for each transfection endpoint and splitting strategy. AGILE and LUMI were initialized from their released pretrained weights and fine-tuned by minimizing mean squared error on the given training set. For each molecule, LUMI used ten three-dimensional conformers generated with ETKDGv3 (22) and optimized with MMFF (23), plus one two-dimensional representation. All 11 representations were used in each training epoch, and their predictions were averaged during validation and testing. Finite conformers were retained when optimization did not converge.

We used threefold cross-validation within each training set for model selection. To keep the procedure consistent across splitting strategies, inner folds kept identical molecular structures together but did not enforce scaffold or component separation. For each inner fit, we selected the number of epochs or boosting rounds that minimized validation mean squared error. XGBoost and MLP hyperparameters were selected by pooled validation squared error across the three folds. Each model was then refitted on the complete outer training set using the median selected number of epochs or boosting rounds. Descriptor preprocessing, including response-based descriptor selection for AGILE, and response scaling were fitted using only the corresponding training records. Predictions were evaluated on the original response scale. We calculated test *R*^2^, RMSE and Pearson *r* separately for each evaluation before averaging.

### Chemical similarity

Chemical similarity was quantified for each unique test lipid by calculating its maximum Tanimoto similarity to a training lipid using whole-molecule sparse atom-pair count fingerprints (16) spanning 1–30 bonds, without chirality. We selected this representation to capture feature multiplicity and topological distances in lipids containing repetitive hydrocarbon chains. Cross-library comparisons used the complete source library as the reference. Illustrative molecular pairs were taken from the partition closest to an 80/20 division among retained records. Component exposure was defined as the proportion of unique test lipids whose corresponding headgroup or tail identity occurred in training.

### Retrospective screening and matched controls

In our screening experiments, we used the held-out predictions from the regression analysis, without additional model selection. We ranked unique lipid structures, averaging measurements and predictions for repeated structures within each candidate pool. Hits were defined as the experimentally best 20% of candidates. We assessed recovery at screening budgets of 10–40%, using 20% for fixed-budget comparisons. Recovery was defined as the fraction of hits selected, and enrichment was defined as the number of hits recovered divided by its expectation under uniform random selection from the same pool. We rounded the numbers of hits and selected candidates up to whole numbers. When candidates tied at either cutoff, we calculated the expected recovery and enrichment assuming random selection among the tied candidates.

In the equal training-set size controls, we kept each headgroup+tails candidate pool unchanged and randomly sampled a new training set with matching numbers of records and unique structures, including the same distribution of repeated records. In these controls, candidate headgroups and tails appeared in training through other lipids, while the candidate structures remained held out. We also evaluated component-exposed training sets containing approximately 80% of each library, while keeping the same candidate structures held out. Sampling did not use transfection values, and training followed the same procedure as the original holdouts.

### Cross-library screening and experimental feedback

For our cross-library screening, we fitted all four learned models to the complete AGILE library, separately for HeLa and RAW264.7, and used them to rank the complete LUMI-lab library. Hyperparameters and training duration were selected from the AGILE random-split validation fits. No LUMI-lab measurements were used for fitting or model selection. We repeated the experiment with five training seeds.

In our active learning analysis, we first fine-tuned LUMI and trained XGBoost on AGILE-HeLa, and then simulated sequential screening of the LUMI-lab library over ten rounds of 20 candidates each. Each round selected the ten highest-ranked untested candidates, as well as ten additional candidates sampled uniformly from the remaining pool to explore beyond the model’s top rankings. Transfection measurements were revealed only after selection, and each candidate was tested once. For each model and seed, we compared an adaptive version with a frozen version that received no further training. Both used the same candidate-selection rule and selected identical first batches. Before rounds 2–10, the adaptive model was updated using all LUMI-lab measurements acquired so far. Each update started from the original AGILE-trained model, keeping the starting point consistent as the acquired training dataset grew. At each update, we fine-tuned LUMI for 19 epochs and added 78 trees to the original AGILE-trained XGBoost ensemble. Both settings were fixed in advance based on validation results from the AGILE-HeLa dataset. Updates used all LUMI-lab measurements acquired so far, without combining them with AGILE measurements. We repeated screening with five seeds and measured cumulative recovery of the experimentally best 20% of the complete LUMI-lab library. Both model-ranked and randomly sampled candidates counted toward the 200-test budget. Expected recovery under uniform random selection was calculated analytically.

### AI use

ChatGPT and Codex (OpenAI) were used to assist with code development and provide feedback on manuscript wording. All AI-assisted outputs have been reviewed, and the authors take full responsibility for the work.

## Acknowledgments

We thank Konstantin Hemker, Rob Scrutton and Vincent Kruit for helpful discussions. D.G. and M.M.S. acknowledge funding from the Research Council of Norway through its Centres of Excellence scheme (262613). L.G.S. is supported by the EPSRC Centre for Doctoral Training in Healthcare Data Science (EP/Y035321/1). M.M.S. acknowledges support from the Royal Academy of Engineering Chair in Emerging Technologies award (CiET2021\94) and the University of Oxford Strategic Research Fund.

## Competing interests

M.M.S. invested in, consults for (or was on scientific advisory boards or boards of directors), and conducts sponsored research funded by companies related to the biomaterials field. All other authors declare that they have no competing interests.

## Data availability

This study used previously published datasets and deep learning models. AGILE data are available in the authors’ Zenodo deposit at https://zenodo.org/records/21422889 (finetuning_set_smiles_plus_features.csv, v2) (4, 14). LUMI-lab data, including the corrected structures, are available in the authors’ Zenodo deposit at https://zenodo.org/records/23928346 (4CR-1920.csv, v2) (8, 15). The pretrained AGILE and LUMI models and their original implementations are available at https://github.com/bowang-lab/AGILE and https://github.com/bowenli-lab/LUMI-lab, respectively.

## Code availability

Code associated with this study will be deposited on Zenodo/GitHub before publication.

## Supplementary Information

### Supplementary Information includes

Supplementary Figures S1–S5.

Supplementary Tables S1–S2.

**Figure S1:**
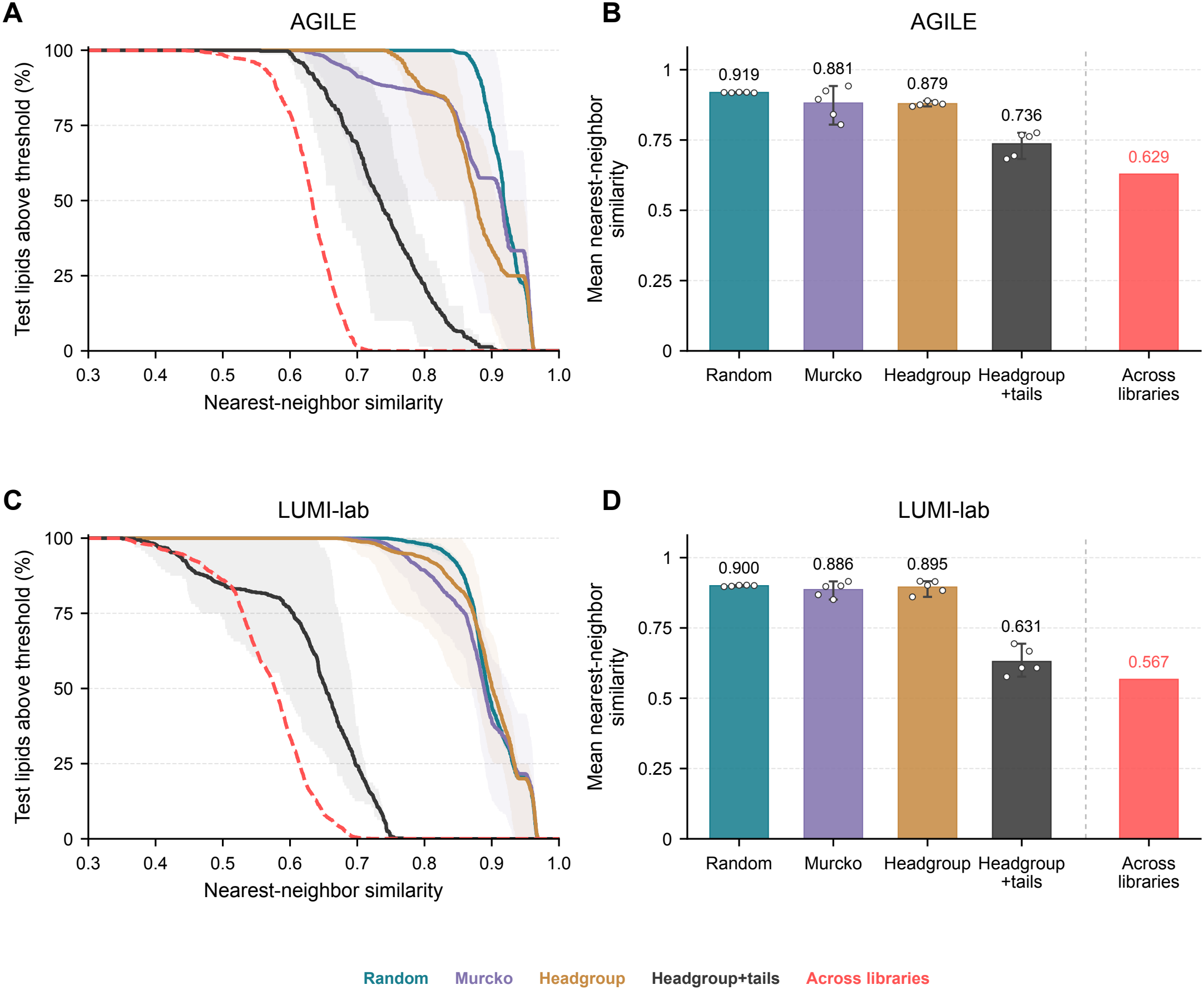
Chemical similarity within and across lipid libraries. **A**,**B**, AGILE. **C**,**D**, LUMI-lab. **A**,**C**, Nearest-training-neighbour atom-pair count Tanimoto similarity. Curves and shading show means and minimum–maximum ranges across *n* = 5 holdouts. **B**,**D**, Mean similarities across holdouts, with minimum–maximum ranges and individual results. Red curves and bars show comparisons with the nearest neighbour in the other library.

**Figure S2:**
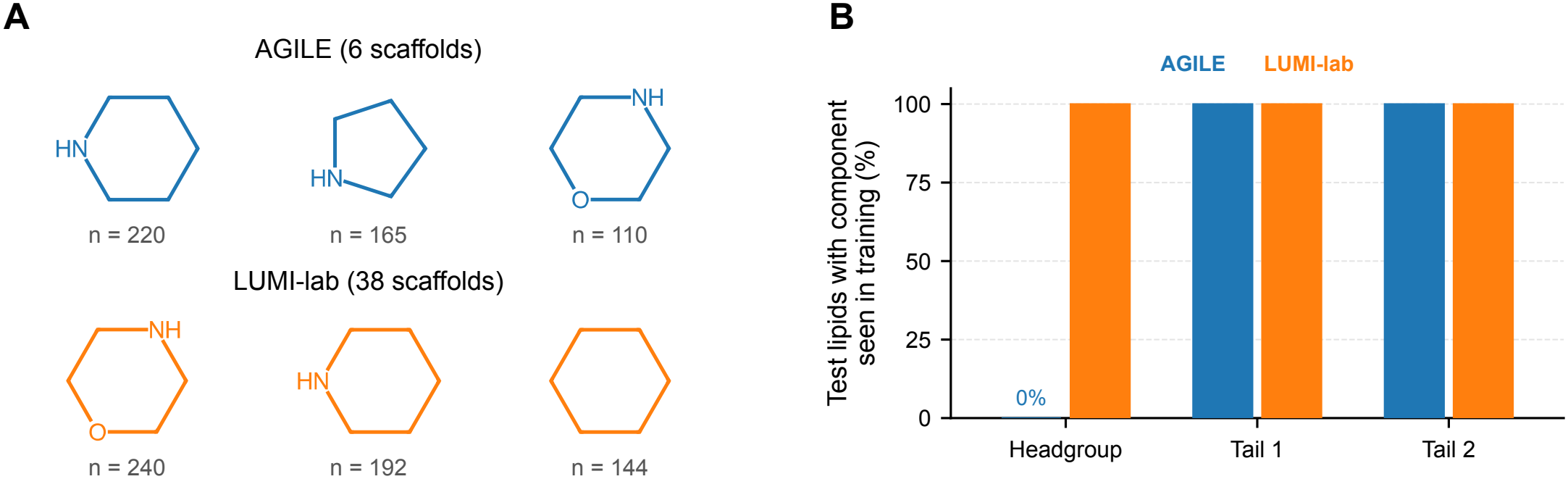
Murcko scaffold splits lead to substantial overlap in lipid components between training and test sets. **A**, The three most common non-empty Murcko scaffolds in AGILE and LUMI-lab, with one representative shown where counts are tied. Counts indicate unique lipid structures in each scaffold group. **B**, Proportion of test lipids whose headgroup or tail identities remain represented in training under Murcko splitting. Results were identical across *n* = 5 holdouts.

**Figure S3:**
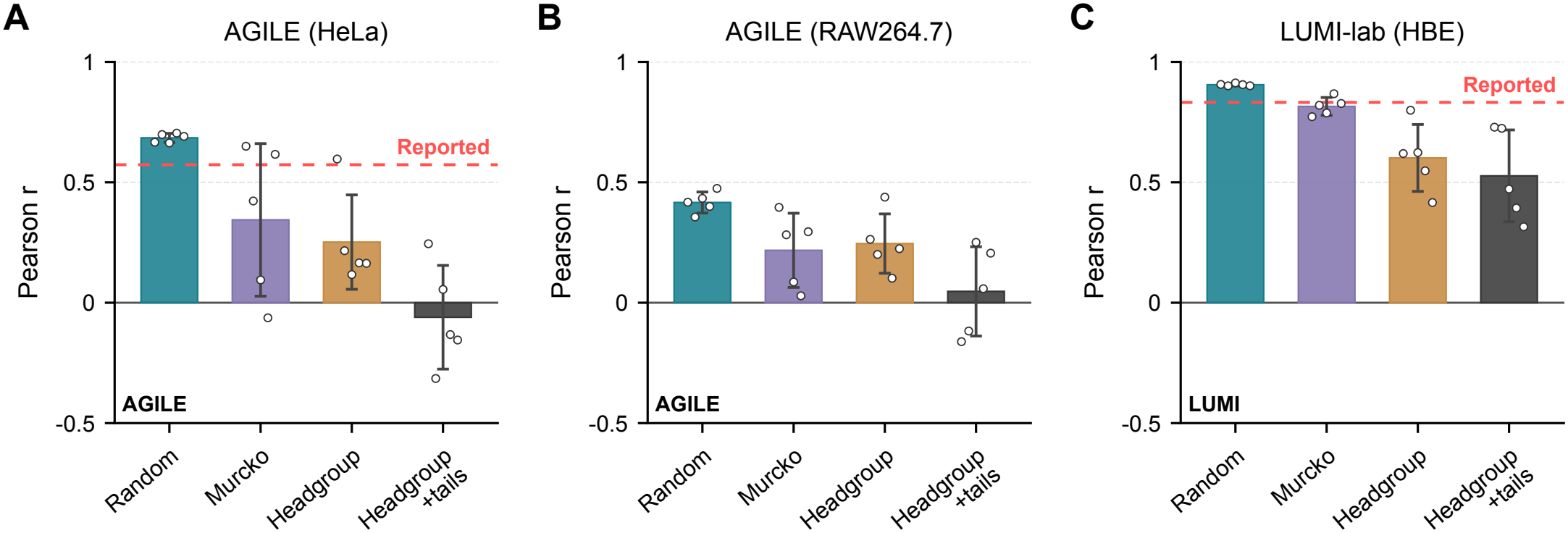
Prediction correlations across splitting strategies versus published values. **A**, AGILE on AGILE (HeLa). **B**, AGILE on AGILE (RAW264.7). **C**, LUMI on LUMI-lab (HBE). Bars show mean Pearson *r*, whiskers show *±*1 sample standard deviation, and points show individual results across *n* = 5 evaluations. Red dashed lines indicate published correlations where available, reported in Xu *et al*. (4) (AGILE) and Xu *et al*. (8) (LUMI-lab).

**Figure S4:**
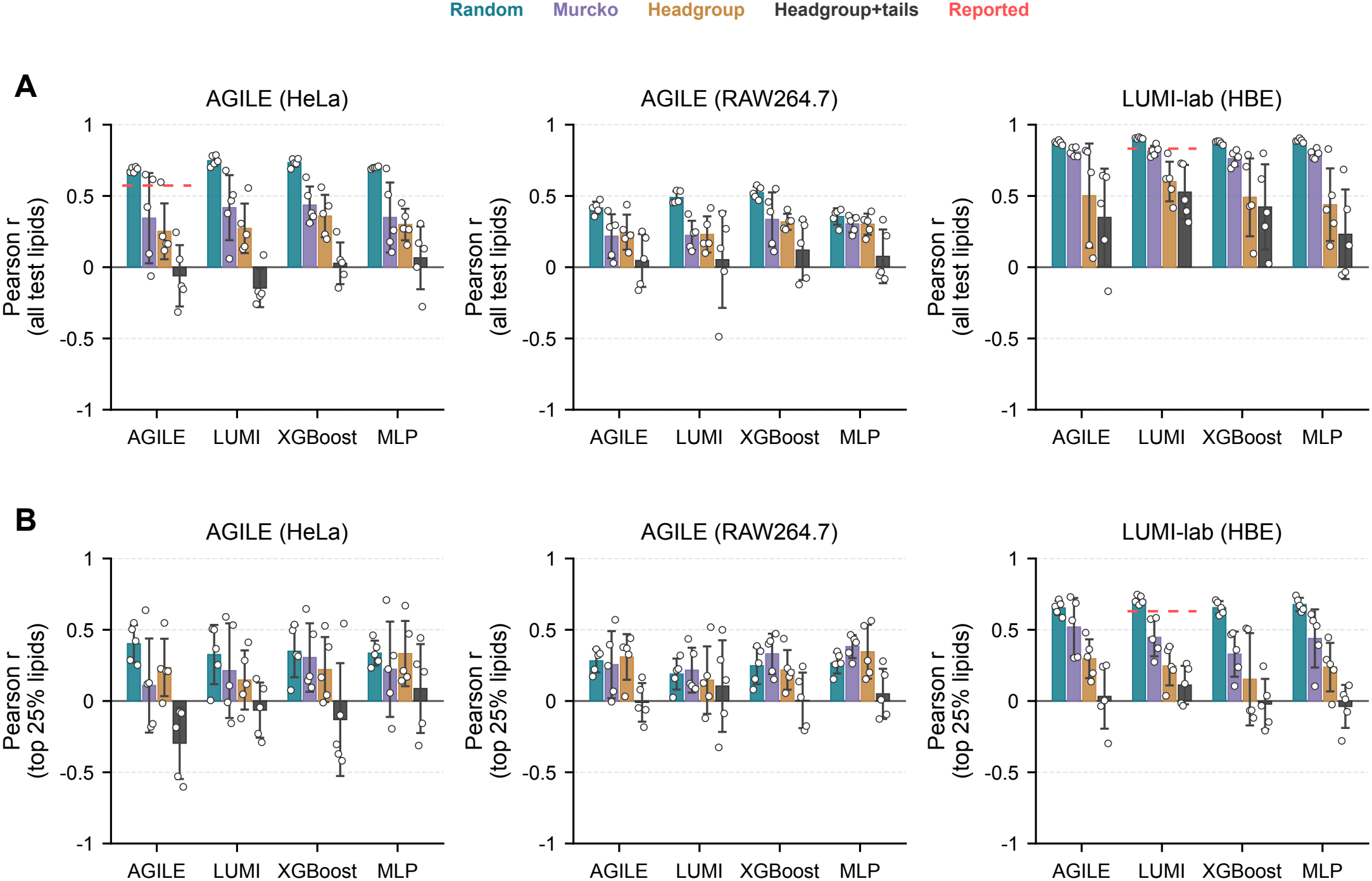
Prediction correlations across models and splitting strategies. **A**, Pearson correlations across all test lipids. **B**, Pearson correlations within the experimentally highest-performing 25% of test lipids. Bars show means, whiskers show *±*1 sample standard deviation, and points show individual results across *n* = 5 evaluations. Red dashed lines indicate published correlations where available, reported in Xu *et al*. (4) (AGILE) and Xu *et al*. (8) (LUMI-lab).

**Figure S5:**
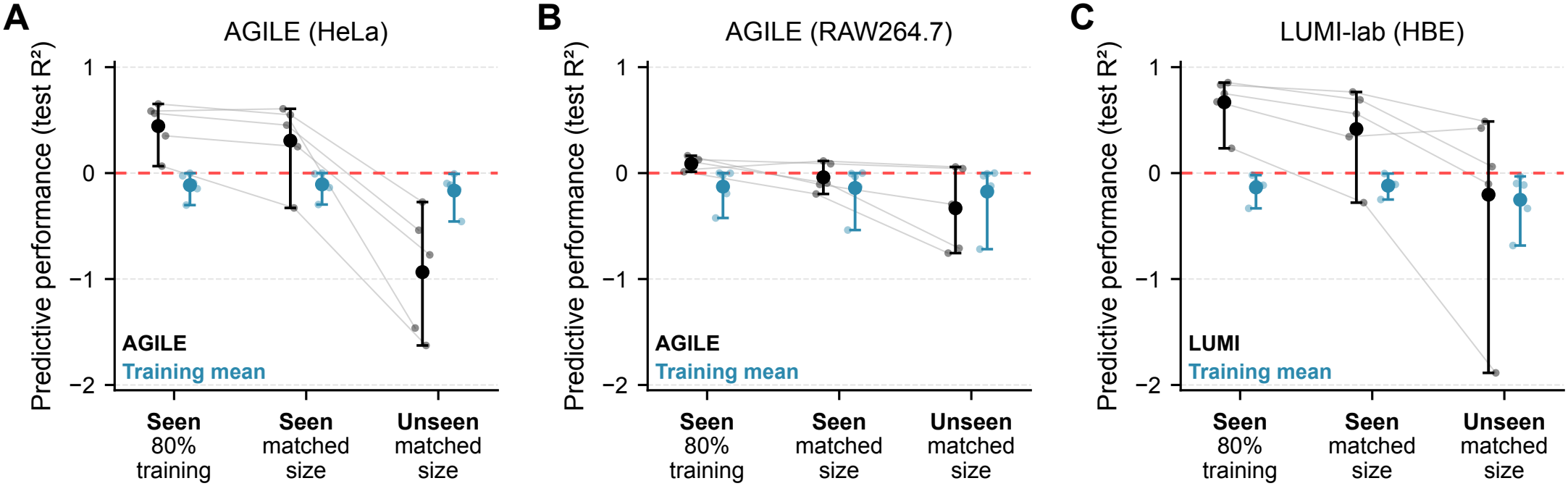
Effects of training-set size and component exposure on transfection prediction. AGILE on AGILE-HeLa (**A**) and AGILE-RAW264.7 (**B**), and LUMI on LUMI-lab (**C**), using identical test lipids across training conditions. Black and blue points indicate the model and training-mean predictor, respectively. Large points show mean *R*^2^, whiskers minimum–maximum ranges, and small points individual results across *n* = 5 repeats. Lines connect matched repeats.

**Table S1:** Transfection prediction across models and splitting strategies. Entries show mean [minimum, maximum] across *n* = 5 evaluations. Best mean values are shown in bold. Pearson *r* is undefined (—) for the constant training-mean predictor.

| Split | Model | Test *R*<sup>2</sup> (↑) | Pearson *r* (↑) | RMSE (↓) |
|---|---|---|---|---|
| **AGILE (HeLa)** |  |  |  |  |
| Random | AGILE | 0.462 [0.427, 0.494] | 0.685 [0.663, 0.704] | 2.320 [2.245, 2.460] |
|  | LUMI | **0.539** [0.473, 0.618] | **0.748** [0.701, 0.787] | **2.143** [2.004, 2.363] |
|  | XGBoost | 0.537 [0.473, 0.577] | 0.734 [0.690, 0.761] | 2.155 [2.033, 2.385] |
|  | MLP | 0.470 [0.457, 0.489] | 0.698 [0.687, 0.708] | 2.305 [2.177, 2.419] |
|  | *Training mean* | −0.003 [−0.010, 0.000] | — | 3.171 [2.983, 3.303] |
| Murcko | AGILE | −0.211 [−1.233, 0.303] | 0.344 [−0.063, 0.650] | 3.340 [2.448, 4.354] |
|  | LUMI | −0.074 [−0.603, 0.396] | 0.418 [0.059, 0.678] | 3.209 [2.386, 4.076] |
|  | XGBoost | **0.163** [0.044, 0.392] | **0.436** [0.310, 0.631] | **2.849** [2.394, 3.198] |
|  | MLP | 0.002 [−0.265, 0.429] | 0.349 [0.105, 0.693] | 3.076 [2.320, 3.295] |
|  | *Training mean* | −0.069 [−0.131, −0.005] | — | 3.224 [3.090, 3.609] |
| Headgroup | AGILE | −0.519 [−1.087, 0.178] | 0.252 [0.117, 0.597] | 3.740 [3.129, 4.299] |
|  | LUMI | −0.327 [−0.923, 0.295] | 0.273 [0.127, 0.556] | 3.489 [2.528, 4.127] |
|  | XGBoost | **−0.108** [−0.576, 0.282] | **0.359** [0.197, 0.561] | **3.199** [2.759, 3.447] |
|  | MLP | −0.126 [−0.555, 0.192] | 0.299 [0.155, 0.451] | 3.242 [3.059, 3.711] |
|  | *Training mean* | −0.137 [−0.467, −0.003] | — | 3.286 [2.903, 3.604] |
| Headgroup+tails | AGILE | −0.935 [−1.627, −0.273] | −0.060 [−0.315, 0.245] | 4.347 [3.590, 4.880] |
|  | LUMI | −1.527 [−3.314, −0.455] | −0.146 [−0.259, 0.086] | 4.880 [4.074, 6.158] |
|  | XGBoost | −0.722 [−1.945, −0.206] | 0.027 [−0.145, 0.249] | 4.076 [3.324, 5.088] |
|  | MLP | −0.439 [−0.840, 0.083] | **0.066** [−0.277, 0.306] | 3.752 [3.323, 4.022] |
|  | *Training mean* | **−0.165** [−0.457, −0.008] | — | **3.426** [3.053, 4.258] |
| **AGILE (RAW264.7)** |  |  |  |  |
| Random | AGILE | 0.140 [0.057, 0.218] | 0.416 [0.356, 0.475] | 1.668 [1.571, 1.806] |
|  | LUMI | 0.132 [−0.037, 0.269] | 0.489 [0.453, 0.538] | 1.669 [1.559, 1.752] |
|  | XGBoost | **0.249** [0.157, 0.318] | **0.523** [0.469, 0.576] | **1.559** [1.444, 1.684] |
|  | MLP | 0.101 [0.063, 0.146] | 0.356 [0.260, 0.404] | 1.709 [1.580, 1.888] |
|  | *Training mean* | −0.004 [−0.011, 0.000] | — | 1.809 [1.650, 2.016] |
| Murcko | AGILE | −0.219 [−0.640, 0.103] | 0.218 [0.029, 0.396] | 1.946 [1.463, 2.603] |
|  | LUMI | −0.205 [−0.301, −0.151] | 0.223 [0.112, 0.373] | 1.948 [1.599, 2.263] |
|  | XGBoost | **0.044** [−0.230, 0.278] | **0.335** [0.111, 0.551] | **1.718** [1.466, 2.076] |
|  | MLP | 0.025 [−0.021, 0.092] | 0.304 [0.222, 0.362] | 1.748 [1.488, 2.013] |
|  | *Training mean* | −0.060 [−0.155, −0.001] | — | 1.820 [1.523, 2.084] |
| Headgroup | AGILE | −0.124 [−0.390, 0.149] | 0.246 [0.102, 0.438] | 1.948 [1.713, 2.206] |
|  | LUMI | −0.221 [−0.391, 0.042] | 0.230 [0.099, 0.416] | 2.041 [1.643, 2.207] |
|  | XGBoost | 0.042 [−0.029, 0.103] | **0.318** [0.264, 0.405] | 1.809 [1.703, 1.966] |
|  | MLP | **0.069** [0.016, 0.108] | 0.302 [0.196, 0.392] | **1.786** [1.590, 2.003] |
|  | *Training mean* | −0.012 [−0.044, 0.000] | — | 1.861 [1.685, 2.025] |
| Headgroup+tails | AGILE | −0.332 [−0.755, 0.058] | 0.047 [−0.162, 0.251] | 2.084 [1.651, 2.471] |
|  | LUMI | −0.566 [−2.219, 0.039] | 0.053 [−0.488, 0.378] | 2.152 [1.784, 2.324] |
|  | XGBoost | −0.425 [−1.904, 0.110] | **0.120** [−0.122, 0.336] | 2.064 [1.848, 2.194] |
|  | MLP | −0.459 [−1.532, 0.080] | 0.076 [−0.083, 0.333] | 2.130 [1.794, 2.475] |
|  | *Training mean* | **−0.174** [−0.718, 0.000] | — | **1.963** [1.633, 2.333] |
| Split | Model | Test *R*<sup>2</sup> (↑) | Pearson *r* (↑) | RMSE (↓) |
| **LUMI-lab (HBE)** |  |  |  |  |
| Random | AGILE | 0.762 [0.728, 0.789] | 0.875 [0.855, 0.893] | 1.959 [1.832, 2.101] |
|  | LUMI | **0.812** [0.803, 0.827] | **0.905** [0.901, 0.913] | **1.741** [1.656, 1.789] |
|  | XGBoost | 0.763 [0.734, 0.780] | 0.875 [0.857, 0.885] | 1.957 [1.870, 2.081] |
|  | MLP | 0.786 [0.755, 0.818] | 0.888 [0.872, 0.905] | 1.856 [1.700, 1.996] |
|  | *Training mean* | −0.001 [−0.002, 0.000] | — | 4.023 [3.986, 4.069] |
| Murcko | AGILE | **0.647** [0.584, 0.704] | 0.808 [0.777, 0.843] | **2.315** [2.095, 2.498] |
|  | LUMI | 0.639 [0.572, 0.741] | **0.815** [0.773, 0.868] | 2.335 [2.182, 2.664] |
|  | XGBoost | 0.570 [0.476, 0.671] | 0.762 [0.693, 0.823] | 2.551 [2.332, 2.948] |
|  | MLP | 0.600 [0.541, 0.694] | 0.794 [0.760, 0.837] | 2.456 [2.318, 2.564] |
|  | *Training mean* | −0.046 [−0.118, −0.006] | — | 4.007 [3.455, 4.391] |
| Headgroup | AGILE | 0.018 [−1.168, 0.642] | 0.502 [0.063, 0.818] | 3.422 [2.401, 4.772] |
|  | LUMI | **0.176** [−0.551, 0.609] | **0.601** [0.416, 0.799] | **3.297** [2.732, 3.725] |
|  | XGBoost | 0.092 [−0.653, 0.568] | 0.490 [0.095, 0.789] | 3.464 [2.873, 4.155] |
|  | MLP | 0.020 [−0.371, 0.633] | 0.439 [0.148, 0.829] | 3.655 [2.646, 4.440] |
|  | *Training mean* | −0.064 [−0.149, −0.005] | — | 3.963 [2.887, 4.380] |
| Headgroup+tails | AGILE | −0.903 [−3.104, 0.306] | 0.349 [−0.169, 0.643] | 4.483 [3.695, 5.427] |
|  | LUMI | −0.203 [−1.886, 0.487] | **0.527** [0.315, 0.729] | **3.694** [2.442, 4.380] |
|  | XGBoost | **−0.130** [−0.947, 0.447] | 0.423 [0.025, 0.799] | 3.775 [3.182, 4.861] |
|  | MLP | −0.302 [−0.973, 0.469] | 0.231 [−0.055, 0.686] | 4.039 [3.407, 4.752] |
|  | *Training mean* | −0.252 [−0.684, −0.031] | — | 4.120 [2.978, 4.900] |

*Continued on next page*

**Table S2:** Training and test sizes across splitting strategies. Component-exposed controls used identical test lipids and matched training-record and unique-structure counts for each headgroup+tails repeat.

| Split | Training records | Test records | Excluded records |
|---|---|---|---|
| **AGILE** |  |  |  |
| Random | 960–961 | 239–240 | 0 |
| Murcko | 720–1,020 | 180–480 | 0 |
| Headgroup | 960 | 240 | 0 |
| Headgroup+tails | 192–288 | 48–72 | 864–936 |
| *– Component-exposed control* | 192–288 | 48–72 | 864–936 |
| *– Component-exposed control (80% training)* | 960–961 | 48–72 | 168–192 |
| **LUMI-lab** |  |  |  |
| Random | 1,536 | 384 | 0 |
| Murcko | 1,488–1,536 | 384–432 | 0 |
| Headgroup | 1,536 | 384 | 0 |
| Headgroup+tails | 384 | 96 | 1,440 |
| *– Component-exposed control (matched size)* | 384 | 96 | 1,440 |
| *– Component-exposed control (80% training)* | 1,536 | 96 | 288 |

